# Evolutionary variation in the TPX2 N-terminal region modulates microtubule dynamics and spindle architecture

**DOI:** 10.64898/2026.12.12.773563

**Authors:** Megan Onyundo, Lucy Brennan, Tasia Bos, Guadalupe E. Pena, Matthew W. Parker, Rebecca Heald

**Author notes:** Corresponding authors: Megan Onyundo and Rebecca Heald.

## Abstract

The dynamic, microtubule-based spindle ensures accurate chromosome segregation during cell division. Although spindle size and architecture vary widely across species, the molecular mechanisms underlying this diversity remain poorly understood. TPX2 is a conserved regulator of microtubule nucleation, organization, and spindle size, yet its intrinsically disordered N-terminal region (IDR), which can co-condense with tubulin, varies considerably in length and charge across metazoans. To investigate how its variation influences microtubule dynamics and spindle architecture, we compared *Xenopus laevis* TPX2 (XL) with a chimeric protein containing the longer N-terminal IDR of the sea urchin *Strongylocentrotus purpuratus* fused to the *X. laevis* C-terminal region (Urchog, UF). This substitution introduced a substantially longer, more negatively charged, and more extensively disordered N-terminal region. With purified tubulin, UF formed larger and more numerous foci with greater tubulin enrichment. In *Xenopus* egg extracts, UF increased microtubule growth rates and reduced microtubule curvature relative to XL. The two proteins also differentially affected spindle architecture, including half-spindle frequency, spindle shape, and spindle-associated TPX2 levels relative to tubulin. Together, these findings demonstrate that evolutionary variation in the TPX2 N-terminal region can alter microtubule dynamics and spindle organization, suggesting a mechanism by which diverse spindle architectures can evolve through modification of conserved assembly factors.

## Introduction

The spindle is a microtubule-based structure that segregates duplicated chromosomes into daughter cells. Errors in chromosome segregation can cause aneuploidy, contributing to developmental disorders and tumorigenesis. Although spindles assemble from tubulin and a conserved set of proteins, comparative studies have revealed substantial variation in spindle architecture across animals (Crowder et al., 2015). This study was motivated by the contrasting meiotic spindle architectures of *Xenopus laevis* and *Strongylocentrotus purpuratus*, particularly differences in centrosome association and the length and organization of astral microtubules. The extent to which evolutionary changes in conserved spindle assembly factors contribute to this diversity remains poorly understood.

Spindle assembly depends on the coordination of microtubule dynamics and motor protein activities by multiple regulatory pathways. A central mechanism involves a gradient of RanGTP around chromosomes that promotes spindle assembly by releasing spindle assembly factors (SAFs) from inhibition by importins (Gruss et al., 2001; Schatz et al., 2003). One such factor is TPX2, a Ran-regulated protein that promotes microtubule nucleation, stabilization, and spindle organization. Originally identified through its role in targeting the kinesin Xklp2 to spindle microtubules (Wittmann et al., 2000), TPX2 also binds and activates Aurora A kinase (Bayliss et al., 2003; Eyers et al., 2003), interacts with Eg5 to regulate spindle organization (Eckerdt et al., 2008; Helmke and Heald, 2014), and cooperates with augmin, γTuRC, and XMAP215 to promote branching microtubule nucleation (Petry et al., 2013; Thawani et al., 2018; Travis et al., 2022). In addition, TPX2 can co-condense with tubulin *in vitro*, a property implicated in the spatial regulation of branching microtubule nucleation in *Xenopus* egg cytoplasm (King and Petry, 2020). These activities position TPX2 as a potential link between local tubulin recruitment, microtubule dynamics, and spindle architecture.

Despite its conserved functions, TPX2 varies considerably in sequence and domain organization across metazoans. Several functional regions have been characterized, but much of the remaining sequence, particularly within the N-terminal region, is predicted to be intrinsically disordered. Intrinsically disordered regions (IDRs) can undergo rapid evolutionary change (Brown et al., 2002; Homma et al., 2018) and can mediate multivalent molecular interactions (Bremer et al., 2022; Dasmeh et al., 2022), with their length and amino acid composition influencing protein condensation and recruitment of binding partners. We observed that the N-terminal region of *S. purpuratus* TPX2 is substantially longer, more negatively charged, and has a higher predicted disorder content than that of *X. laevis* TPX2. We hypothesized that these differences could alter TPX2 activity and contribute to species-specific spindle architectures.

To investigate this possibility, we used *X. laevis* egg extracts, which allow us to examine centrosome-independent microtubule nucleation and spindle assembly, alongside assays using purified tubulin. In both systems, we compared recombinant *X. laevis* TPX2 (XL) with a chimeric protein termed Urchog (Urchin-Frog, UF) in which residues 1–156 were replaced by residues 1–383 of *S. purpuratus* TPX2. Retaining the *X. laevis* C-terminal region allowed us to evaluate the effects of evolutionary variation in the TPX2 N-terminus within a common biochemical environment. We then compared the effects of XL and UF on tubulin association, microtubule dynamics, and spindle assembly. Our findings reveal that variation in the TPX2 N-terminal region influences multiple aspects of spindle assembly and architecture, suggesting a mechanism by which evolutionary changes in a conserved spindle assembly factor may contribute to spindle diversity across species.

## Results

### The intrinsically disordered N-terminal region of TPX2 varies across species

TPX2 is conserved across metazoans, but its domain organization varies considerably (Figure 1A, B, D). Sequence conservation is highest in the C-terminal region, which contains the Eg5 and microtubule-binding domains. In contrast, the N-terminal region is poorly conserved in both sequence and length (Figure 1D). Despite this variability, all orthologs examined contain a high-confidence α-helix in their N-terminal region, beginning at positions ranging from residue 150 to 407 (Figure 1A, B, D, annotated in red). We used this conserved structural feature to define the preceding N-terminal sequence for comparative analysis. The N-terminal IDRs also differ in their physicochemical properties, as reflected in their predicted isoelectric points and net charges at pH 7.5 (Figure 1C). Both properties vary widely, with isoelectric points ranging from 4.5 to 10 and net charges from −41 to +28. The *S. purpuratus* N-terminus was the most negatively charged of those examined, and net charge did not appear to depend on N-terminal length. Given the differences in N-terminal length and charge between *Xenopus laevis* and *Strongylocentrotus purpuratus* (Figure 1C, D), we generated a TPX2 chimera termed Urchog (Urchin-Frog, UF) to investigate the functional consequences of this N-terminal divergence (Figure 1E). We replaced residues 1–156 of *X. laevis* TPX2 with residues 1–383 of *S. purpuratus* TPX2, retaining the *X. laevis* C-terminal region to preserve known interactions with spindle assembly factors, including Xklp2 and Eg5, in the *X. laevis* egg extract system (Figure 1E). Like *X. laevis* TPX2, the sea urchin-derived N-terminus is predicted to contain the nuclear localization sequence involved in importin-mediated regulation. Disorder predictions indicate that UF contains a substantially extended intrinsically disordered N-terminal region (Figure 1E; Figure S1). We expressed and purified recombinant GFP-tagged *X. laevis* TPX2 (XL) and Urchog (UF) (Figure 1F).

**Figure 1.**
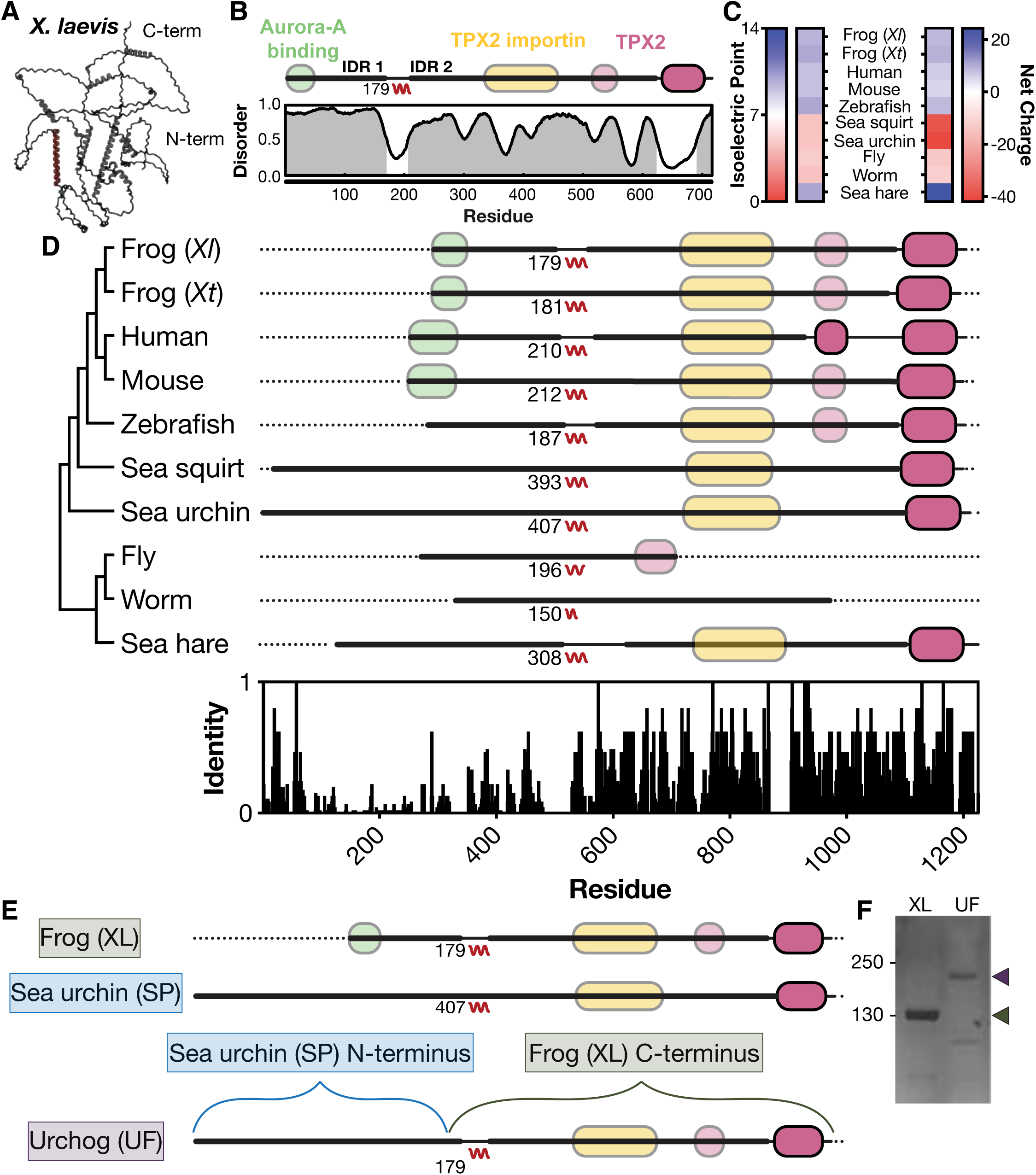
Evolutionary variation in the TPX2 N-terminal region and design of the Urchog chimera. **(A)** AlphaFold3 (AF3) structure prediction of *Xenopus laevis* TPX2. N- and C-termini are labeled. The first high-confidence helix, 32 amino acids in length, is highlighted in red. **(B)** TPX2 sequence architecture schematic for *Xenopus laevis*. Pfam-predicted domains are shown as Aurora-A binding (green), TPX2 importin (yellow), and TPX2 (pink); domains rendered semi-transparent are overlapped by a predicted disordered region. Bold segments of the schematic indicate long disordered regions predicted by Metapredict, labeled IDR1 and IDR2 to denote the first and second predicted regions; dotted segments indicate absent residues. The red symbol marks the first high-confidence AF3 helix, which is approximately 32 amino acids long; the adjacent number gives the residue at which the helix begins. Lower panel: Metapredict plot of the per-residue disorder probability. **(C)** Isoelectric point (pI) and net charge at pH 7.5 of the N-terminal region of each ortholog in (D), defined as residue 1 through the residue preceding the first high-confidence AF3 helix. Values are shown as heatmaps with the scale alongside each column. **(D)** Domain organization of TPX2 across selected metazoan orthologs, with the species tree at left and schematics aligned on the TPX2 domain. Predicted domains and annotations are the same as in (B). Lower panel: mean pairwise identity per alignment position from a multiple sequence alignment of all 16 orthologs, where 1 indicates complete conservation. **(E)** Domain schematics of *X. laevis* TPX2 (XL, 715 aa), *Strongylocentrotus purpuratus* TPX2 (SP, 950 aa), and the SP–XL chimera (Urchog, UF, 942 aa), generated by fusing SP residues 1–383 to XL residues 157–715. Blue indicates SP-derived sequence, green indicates XL-derived sequence, and white indicates nuclear localization sequences (NLSs). **(F)** Coomassie-stained SDS-PAGE of purified recombinant XL (green arrowhead) and UF (purple arrowhead) TPX2. Molecular weight markers (130 and 250 kDa) are indicated.

### The TPX2 N-terminal substitution enhances tubulin enrichment *in vitro*

The N-terminal region of TPX2 has been linked to tubulin association *in vitro* (King and Petry, 2020). To determine whether XL and UF differ in their association with tubulin, we combined 75 nM GFP-tagged TPX2 with 300 nM rhodamine-labeled tubulin and imaged the resulting structures by fluorescence microscopy (Figure 2A). Foci containing both TPX2 and tubulin were quantified across three independent experiments (Figure S2). UF formed 2.3-fold more foci than XL, and these foci were substantially larger, with mean areas of 7.19 µm² and 2.54 µm², respectively (Figure 2B, C). Although mean TPX2 fluorescence intensity within foci was similar between conditions (Figure 2D), tubulin fluorescence was approximately 48% higher in UF foci (Figure 2E). Consistent with greater tubulin enrichment, the tubulin-to-TPX2 fluorescence-intensity ratio was higher with UF than with XL (1.14 versus 0.99; Figure 2F). Previous work has shown that microtubules can nucleate from similar TPX2-tubulin foci (King and Petry, 2020).

**Figure 2.**
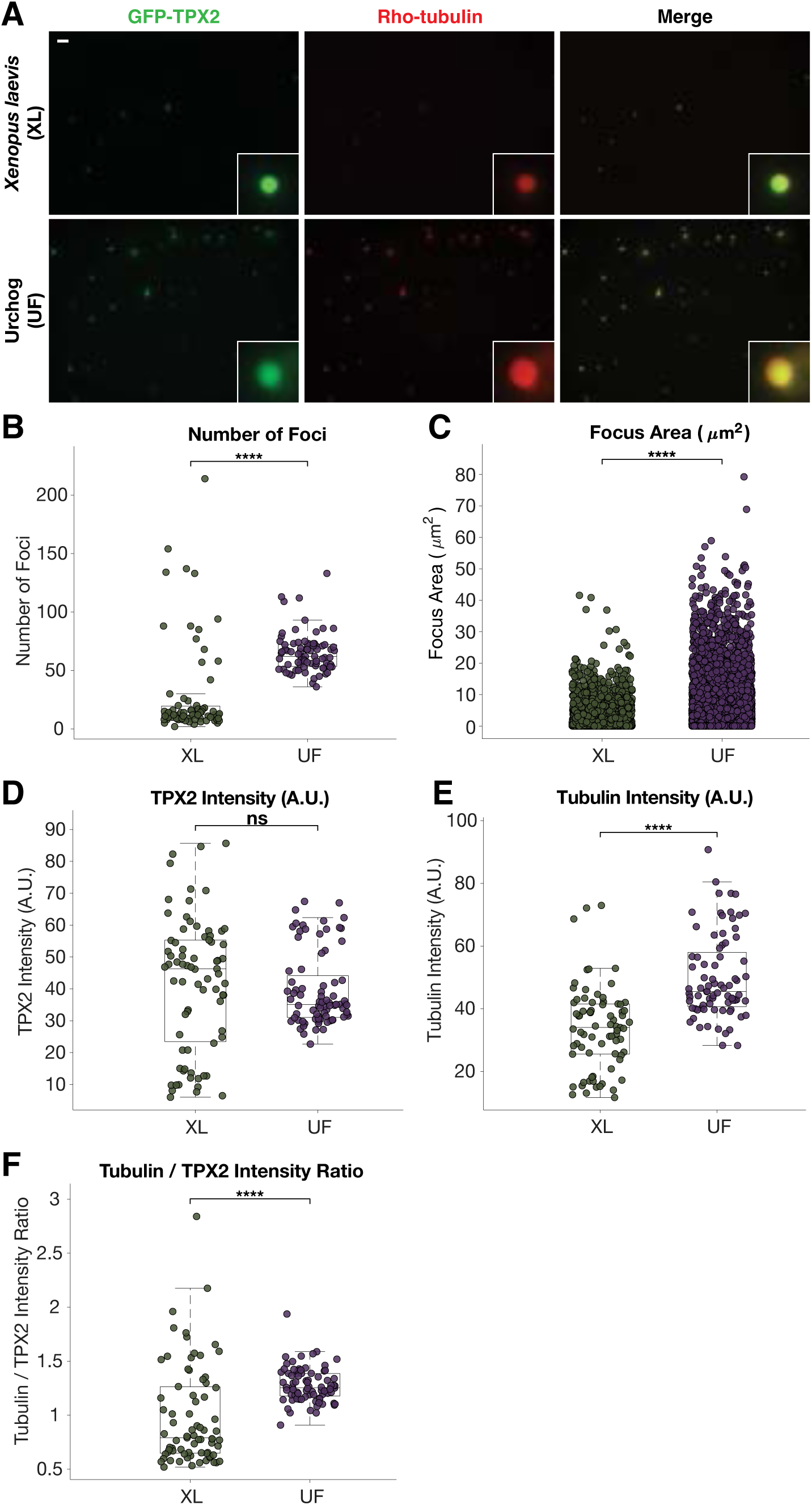
The TPX2 N-terminal substitution increases focus formation and tubulin enrichment. **(A)** Representative images of *in vitro* foci formed at physiological salt (0.1 M KCl) with GFP-TPX2 (75 nM) and Rho-tubulin (300 nM) for XL and UF TPX2, with merge. Scale bar, 10 µm. **(B)** Number of foci per field of view for XL and UF at 75 nM. Each point represents one field of view; n = 75 fields (XL) and 80 fields (UF) from 3 replicates. Unpaired two-tailed t-test, ****p < 0.0001. **(C)** Area of individual foci for XL and UF at 75 nM. Each point represents a single focus; n = 2,151 foci (XL) and 5,192 foci (UF) from 75 and 80 fields, respectively, across 3 replicates. Unpaired two-tailed t-test, ****p < 0.0001. **(D)** TPX2 intensity within foci for XL and UF at 75 nM. Each point represents the mean TPX2 intensity of all foci in one field of view; n = 75 fields (XL) and 80 fields (UF) from 3 replicates. Unpaired two-tailed t-test, not significant. **(E)** Tubulin intensity within foci for XL and UF at 75 nM. Each point represents the mean tubulin intensity of all foci in one field of view; n = 75 fields (XL) and 80 fields (UF) from 3 replicates. Unpaired two-tailed t-test, ****p < 0.0001. **(F)** Ratio of tubulin to TPX2 intensity within foci for XL and UF at 75 nM. Each point represents the ratio for one field of view, calculated from the mean intensities in D and E; n = 75 fields (XL) and 80 fields (UF) from 3 replicates. Unpaired two-tailed t-test, ****p < 0.0001.

### The TPX2 N-terminal substitution increases microtubule growth rate and reduces network curvature

To compare the effects of XL and UF on microtubule dynamics, we supplemented metaphase-arrested *X. laevis* egg extracts with 100 nM recombinant XL or UF TPX2 in the presence of endogenous TPX2, thereby approximately doubling the total TPX2 concentration based on previous estimates of TPX2 levels (Helmke and Heald, 2014). We visualized branching microtubule networks by total internal reflection fluorescence (TIRF) microscopy (Figure 3A) and measured microtubule growth rates by tracking EB1-mCherry comets at growing microtubule plus ends. Microtubules grew faster in UF-supplemented extracts than in XL-supplemented extracts (Figure 3B). The resulting microtubule networks also differed in morphology, with straighter microtubules in UF-supplemented extracts than in XL-supplemented extracts (Figure 3C). To quantify this difference, we fitted circles to the outermost microtubules of individual networks and calculated curvature as the inverse of the fitted radius. Mean network curvature was approximately 39% lower with UF than with XL (Figure 3D; Figure S3). Thus, UF altered both microtubule growth rate and network geometry relative to XL.

**Figure 3.**
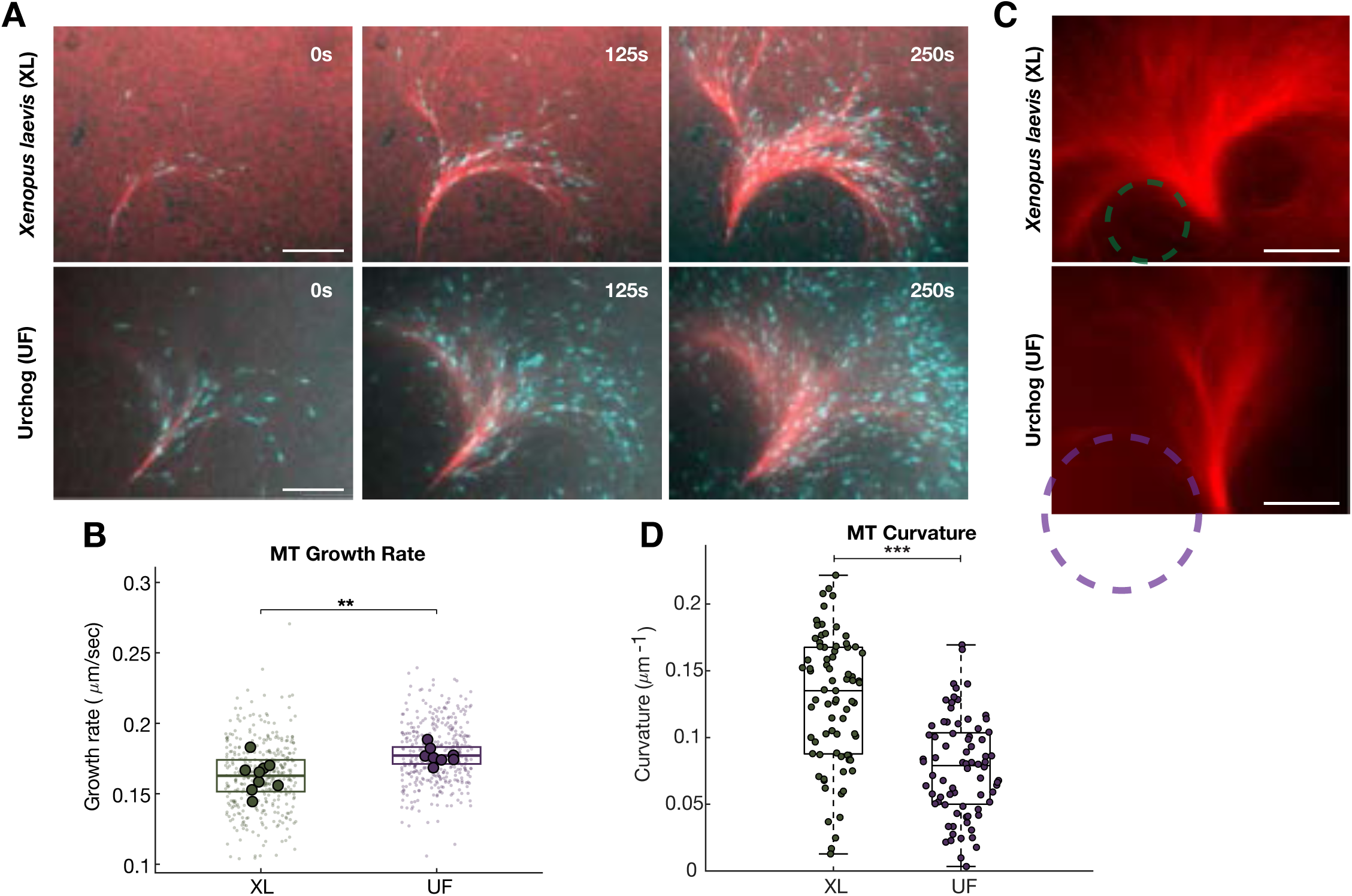
The TPX2 N-terminal substitution increases microtubule growth rate and reduces curvature. **(A)** Representative time-lapse images of branched microtubule networks grown in *Xenopus laevis* egg extract supplemented with either 100 nM XL or UF TPX2 in the presence of endogenous TPX2. TPX2 (red) and EB1 (cyan), marking growing microtubule plus ends, were imaged every 5 s for 10 min. Scale bar, 10 µm. **(B)** Quantification of microtubule growth rate, calculated from EB1 comet tracking (u-track2). Each small point represents the growth rate of an individual EB1 track, and the large points overlaid represent the average growth rate of an entire aster (30–70 tracked growth events per aster). Boxes show mean ± SD. The statistical comparison was performed on per-aster averages; n = 9 asters for XL, n = 8 asters for UF, pooled across 4 extracts. Unpaired two-tailed t-test, **p < 0.01. **(C)** Representative still images from branched microtubule network assays as in (A), with dashed circles indicating the regions used for curvature quantification in XL (green) and UF (purple) conditions. Scale bar, 10 µm. **(D)** Quantification of microtubule curvature, calculated as the inverse of the radius (C = 1/r) of a circle fit to the microtubule branching array regions highlighted in (C). Each point is one curvature measurement from a microtubule branching array; n = 77 arrays for XL and n = 76 arrays for UF; n = 6 extracts. Unpaired two-tailed t-test, ***p < 0.001.

### UF TPX2 increases half-spindle frequency and alters bipolar spindle shape

To determine how variation in the TPX2 N-terminal region affects spindle assembly, we added sperm nuclei to *X. laevis* egg extracts supplemented with 100 nM recombinant XL or UF TPX2, as in the microtubule dynamics assays, with buffer-treated extracts serving as controls. After 50 to 60 minutes, reactions were fixed and stained for microtubules, DNA, and TPX2 (Figure 4A). Structures were classified as bipolar spindles or half-spindles, the latter defined as polarized microtubule arrays with a single focused pole and associated chromatin. Half-spindles accounted for 47% of structures with UF, compared with 23% with XL and 1% in controls (Figure 4B).

**Figure 4.**
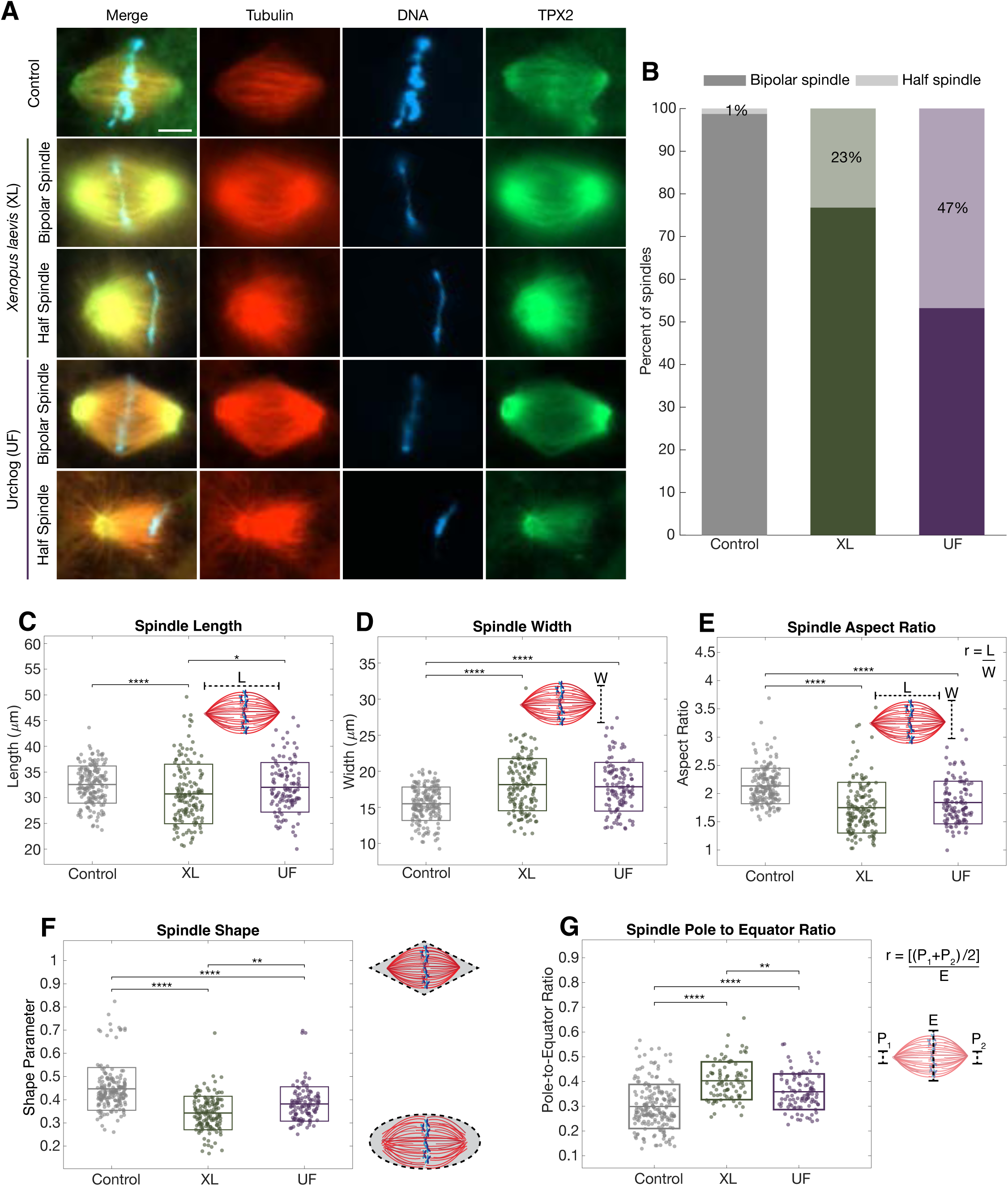
UF TPX2 increases half-spindle frequency and alters spindle morphology. **(A)** Representative immunofluorescence images of spindles assembled in *Xenopus laevis* egg extract after addition of recombinant XL or UF TPX2 at 100 nM in the presence of endogenous TPX2. Columns show the merged image, Rho-tubulin, Hoechst-stained DNA, and anti-TPX2. A control spindle is shown, along with bipolar and half-spindle examples for XL and UF, with the latter defined as polarized microtubule arrays with a single focused pole and associated chromatin. Scale bar, 10 µm. **(B)** Frequency of bipolar and half spindles for each condition. n = 242 control, n = 246 XL, n = 295 UF spindles, pooled from three extracts. Half-spindle frequency differed significantly between all pairwise comparisons (Fisher’s exact test, Bonferroni-corrected, ****p < 0.0001 for all). **(C)** Spindle length: pole-to-pole distance, L. Control, 100 nM XL, and 100 nM UF conditions are shown in (C–G). n = 182 control, n = 146 XL, n = 115 UF bipolar spindles. Each point represents one spindle. Boxes show mean ± SD. Normality was assessed for each group (Lilliefors test). Groups were compared by one-way ANOVA with Tukey-Kramer post hoc test when all groups were normally distributed, or by Kruskal-Wallis test with Dunn-Sidak post hoc test when they were not. *p < 0.05, **p < 0.01, ***p < 0.001, ****p < 0.0001; non-significant comparisons not shown. **(D)** Spindle width: width at the equator, W. **(E)** Spindle aspect ratio: L/W, where L is the spindle length and W is the spindle width. **(F)** Spindle shape parameter, quantifying deviation of the spindle outline from a fitted ellipse defined by spindle length and equatorial width. Values near 0 indicate a close fit to the ellipse; values approaching 1 indicate greater deviation toward a more diamond-shaped spindle. **(G)** Spindle pole-to-equator ratio: r = ((P_1_ + P_2_)/2)/E, where P1 and P2 are the spindle widths measured at each pole, and E is the spindle width at the equator.

Previous work has shown that defects in spindle bipolarity can be accompanied by changes in spindle geometry (Ono et al., 2024; Silkworth and Cimini, 2012). We therefore compared the morphology of bipolar spindles in control extracts and those supplemented with XL or UF. UF spindles were approximately 4% longer than XL spindles, a statistically significant difference (Figure 4C). Both recombinant proteins increased equatorial spindle width relative to controls (Figure 4D), resulting in lower length-to-width aspect ratios (Figure 4E). To further characterize spindle shape, we applied Fourier analysis to spindle outlines, generating a shape parameter ranging from 0 (ellipse-like) to 1 (diamond-like). This parameter was highest in controls (0.45), followed by UF (0.38) and XL (0.34) (Figure 4F), indicating that UF spindles were modestly more diamond-like than XL spindles, although both were more elliptical than controls. Consistent with this difference, the pole-to-equator width ratio was lower with UF than with XL, reflecting relatively narrower poles (Figure 4G; Figure S4). Together, these results indicate that variation in the TPX2 N-terminal region affects both spindle bipolarity and the geometry of bipolar spindles.

### UF supplementation reduces spindle-associated TPX2 fluorescence relative to tubulin

Given the differences in bipolar spindle morphology, we next examined whether XL and UF supplementation differentially affects TPX2 distribution along the spindle axis. The TPX2 antibody used here recognizes XL and UF similarly and detects both endogenous and recombinant protein. TPX2 is concentrated near spindle poles, where it contributes to microtubule organization (Wittmann et al., 2000). We measured TPX2 and tubulin fluorescence along the spindle axis, from pole to pole in bipolar spindles and from the pole toward chromatin in half-spindles (Figure 5A). In bipolar spindles, TPX2 was enriched near the poles in both XL- and UF-supplemented extracts, whereas controls showed smaller polar peaks and an additional central peak (Figure 5B). Mean TPX2 fluorescence was 31% lower with UF than with XL, despite similar tubulin fluorescence (Figure 5B, C). Consequently, the TPX2-to-tubulin fluorescence ratio was 22% lower with UF than with XL in bipolar spindles (Figure 5D), with a similar reduction observed in half-spindles (Figure S5A–C). Together, these results indicate that the N-terminal substitution alters the relative association of TPX2 and tubulin both *in vitro* and in spindles assembled in egg extracts.

**Figure 5.**
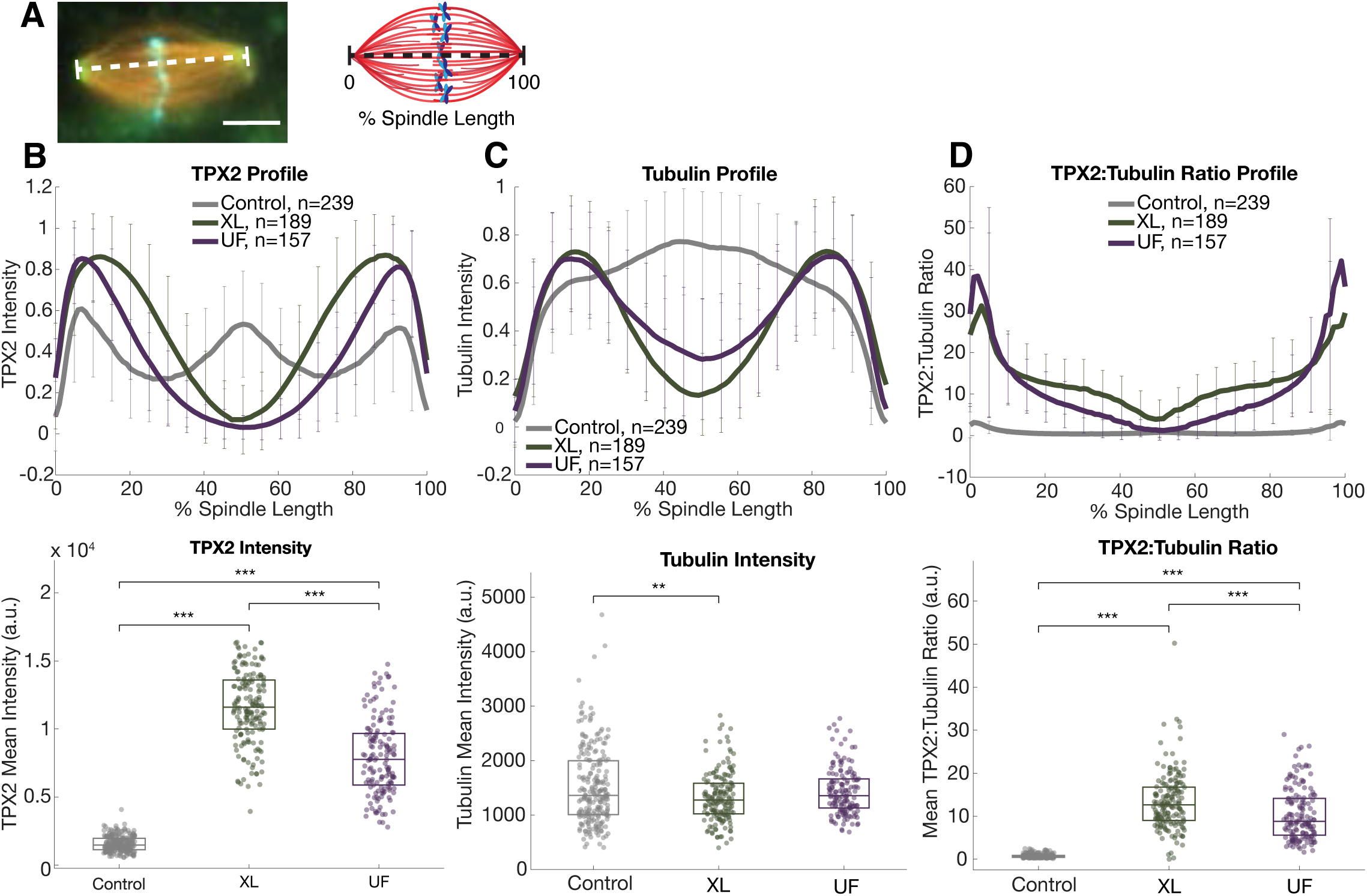
TPX2 and tubulin intensity distribution along the spindle axis in extracts with XL or UF TPX2 addition. **(A)** Left: representative control spindle with tubulin (red), TPX2 (green), and DNA (cyan) shown. A line 24 pixels wide was drawn by hand from pole to pole along the spindle axis. Right: schematic showing how spindle length was normalized, with the full spindle length set to 100%, for the intensity profiles. Scale bar, 10 µm. **(B)** Top: normalized TPX2 intensity along the spindle axis (0–100% pole-to-pole) for control, 100 nM XL, and 100 nM UF spindles. Bottom: mean TPX2 intensity per spindle for each condition. n = 182 control, n = 146 XL, n = 115 UF bipolar spindles. Each point represents one spindle. Profile plots show median and quartiles. Statistical comparisons were performed by one-way ANOVA with Tukey-Kramer post hoc test. *p < 0.05, **p < 0.01, ***p < 0.001; non-significant comparisons not shown. **(C)** Top: normalized tubulin intensity along the spindle axis for the same conditions. Bottom: mean tubulin intensity per spindle for each condition. **(D)** Top: TPX2:tubulin intensity ratio (background-subtracted, TPX2 signal normalized to tubulin signal) along the spindle axis. Bottom: mean TPX2:tubulin ratio per spindle for each condition.

## Discussion

Spindle architecture varies considerably across species despite the conservation of many assembly factors. We investigated whether evolutionary variation in the intrinsically disordered N-terminal region of TPX2 could contribute to this diversity by replacing the *Xenopus laevis* N-terminus with its *Strongylocentrotus purpuratus* counterpart. Compared with *X. laevis* TPX2 (XL), the resulting chimera (UF) exhibited greater tubulin enrichment *in vitro*, increased microtubule growth rates, reduced microtubule network curvature, and altered spindle architecture, including reduced spindle-associated TPX2 relative to tubulin. Together, these findings suggest that tubulin recruitment and microtubule dynamics may be tuned through evolutionary variation in the length and sequence composition of the TPX2 N-terminal region.

Both the length and amino acid composition of the TPX2 N-terminal region vary considerably among orthologs and may contribute to the differences in microtubule organization and spindle architecture observed here. Across the species we examined, N-terminal net charge varied widely, and the *S. purpuratus* N-terminus was the most negatively charged. Because the C-terminal tails of α- and β-tubulin are themselves highly acidic, a negatively charged IDR could experience electrostatic repulsion from the negatively charged microtubule surface. Such repulsion could limit self-association and microtubule bundling, similar to the projection domains of some neuronal MAPs (Chen et al., 1992; Chung et al., 2015). Such effects could influence microtubule organization, but electrostatic repulsion alone does not explain the greater tubulin enrichment in UF foci. In egg extracts, but not in the purified-protein assay, sequence variation may also influence importin-mediated regulation of TPX2, although whether differences in overall N-terminal charge affect importin binding or RanGTP-dependent release remains unknown (Safari et al., 2021).

Previous studies have shown that TPX2 can co-condense with tubulin and promote branching microtubule nucleation (King and Petry, 2020; Safari et al., 2021). UF formed larger and more numerous TPX2-tubulin foci than XL, with greater relative tubulin enrichment despite similar TPX2 fluorescence. Although we did not establish whether these foci represent condensates, the results suggest that N-terminal variation influences TPX2-tubulin interactions. A longer IDR may provide additional opportunities for multivalent interactions, although amino acid composition could also contribute (Bremer et al., 2022; Dasmeh et al., 2022). Greater local tubulin enrichment could increase subunit availability for polymerization (Hernandez-Vega et al., 2017), potentially explaining the faster microtubule growth observed with UF in egg extracts. Whether faster growth contributes directly to reduced curvature remains unclear; differences in microtubule bundling or network organization could also contribute. These effects may be relevant to the prominent astral microtubule arrays in *S. purpuratus* spindles, which differ substantially from those of *X. laevis* (Crowder et al., 2015). The combined effects on growth and curvature suggest that N-terminal variation influences microtubule network geometry, with potential consequences for spindle organization.

Consistent with the proposed model (Figure 6), UF increased the frequency of half-spindles relative to XL (47% versus 23%) and modestly altered bipolar spindle shape, producing relatively narrower poles. Faster microtubule growth and altered network geometry could disrupt the balance between microtubule assembly and motor-dependent organization required for bipolarity. UF supplementation also resulted in lower spindle-associated TPX2 fluorescence relative to tubulin, suggesting altered TPX2 localization or retention. Because recombinant proteins were added in the presence of endogenous TPX2, XL supplementation increased total TPX2 abundance rather than simply replacing the endogenous protein. The increased half-spindle frequency and altered morphology relative to controls are consistent with the known dosage dependence of spindle architecture (Helmke and Heald, 2014). UF had a substantially stronger effect on bipolarity at the same added concentration. One possibility is that the extended *S. purpuratus* N-terminal region has evolved in the context of centrosome-associated spindle assembly, where centrosomes help organize astral microtubule arrays. In the centrosome-independent environment of *Xenopus* egg extracts, enhanced microtubule assembly or altered microtubule organization driven by UF may instead interfere with the establishment or maintenance of spindle bipolarity, increasing the frequency of half-spindles.

**Figure 6.**
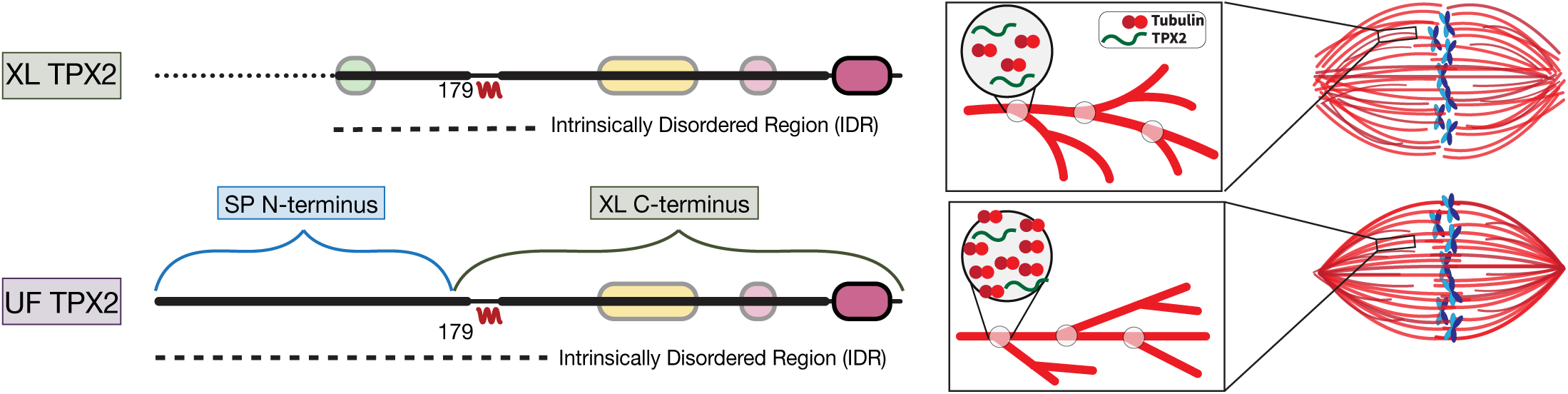
Proposed model for how variation in the TPX2 N-terminal region influences focus formation, microtubule dynamics, and spindle architecture. Proposed model in which variation in the TPX2 N-terminal region enhances tubulin enrichment in foci, potentially increasing local tubulin availability for microtubule assembly. Changes in microtubule growth and network geometry may in turn contribute to altered spindle architecture. This relationship remains to be tested.

Several limitations remain. The UF chimera differs from XL in both N-terminal length and sequence composition, preventing us from assigning the effects specifically to either property. The substituted region also includes a putative Aurora A-binding site and NLS, potentially altering regulation by Aurora A and importins. Furthermore, recombinant proteins were added in the presence of endogenous TPX2, and the purified-protein and egg extract assays used different biochemical conditions. Additional experiments that independently vary N-terminal length, charge, and sequence composition will be needed to identify the molecular features responsible for the observed effects.

This study was motivated by the contrasting meiotic spindle architectures of *X. laevis* and *S. purpuratus* (Crowder et al., 2015). Their differences in centrosome association and astral microtubule organization raise the possibility that TPX2 has evolved to function in distinct spindle assembly environments. Whether N-terminal length or charge correlates with spindle architecture, reproductive strategies, or other species-specific traits across metazoans remains to be determined. Although our experiments do not establish that TPX2 explains these species-specific differences, they demonstrate that replacing a divergent N-terminal region is sufficient to alter microtubule behavior and spindle architecture in a common cytoplasmic environment, independently of centrosomes. Thus, evolutionary variation in disordered regions of conserved spindle assembly factors may contribute to spindle diversity without changing the core assembly machinery.

## Materials and Methods

### Bioinformatic analysis of TPX2 orthologs

Sixteen TPX2 orthologs were selected from metazoan species. Sequences were aligned with Muscle5. Per-column pairwise identity was calculated with a custom Python script. For each alignment column, all unique sequence pairs were compared. Identity was defined as the proportion of pairs sharing the same amino acid. Gaps were not scored as identities. The domains for each ortholog were predicted using Pfam. Disordered regions were predicted with Metapredict. Structures were predicted with AlphaFold 3. The isoelectric point and net charge at pH 7.5 were calculated for the disordered N-terminal region of each ortholog. This region was defined as the first residue through the residue preceding the first high-confidence α-helix in the AlphaFold 3 model.

### *Xenopus* egg extract

Egg extracts from *X. laevis* were prepared as previously described (Hannak and Heald, 2006; Maresca and Heald, 2006). *X. laevis* eggs were dejellied and then fractionated in a Sorvall HB-6 rotor for 16 min at 10,200 rpm. The cytoplasmic layer was then isolated and supplemented with 10 µg/ml LPC, 20 µg/ml CytoB, and 1× energy mix. The mixture was maintained on ice.

### Spindle assembly reactions

Fresh *X. laevis* egg extract was prepared and supplemented with 0.3 µM rhodamine-labeled porcine tubulin. Spindle reactions contained 25 µl cytostatic-factor (CSF) metaphase-arrested extract and *X. laevis* sperm at a final concentration of 500 nuclei per µl. Recombinant proteins were added before the start of spindle assembly reactions. For control experiments, equivalent volumes of CSF-XB were used. Reactions were carried out at room temperature and flicked every 10 min until spindle assembly was complete, after approximately 45–60 min.

### Protein purification

Proteins used in the study:

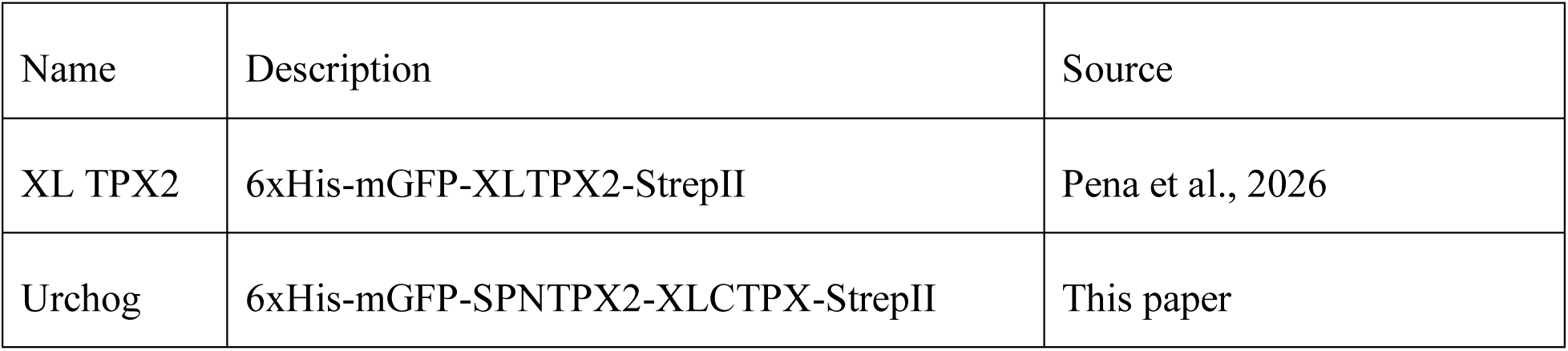

6xHis-mGFP-SPNTPX2-XLCTPX-StrepII was cloned into the pHAT2 vector (Addgene #112583) using NEBuilder HiFi DNA Assembly Master Mix (NEB #E2621). Plasmids were transformed into BL21-CodonPlus (DE3)-RIPL competent cells (supplied by the Welch Lab), and cultures were grown to an OD600 of ∼0.6 at 37°C. Protein expression was induced with 750 µM isopropyl β-D-1-thiogalactopyranoside (IPTG) and carried out for 4–5 h at 37°C. Cells were pelleted, resuspended in lysis buffer (50 mM Hepes, 20 mM Imidazole, 750 mM NaCl, 25 mM Sucrose, pH 7.75) containing cOmplete™, Mini, EDTA-free Protease Inhibitor Cocktail (Millipore #04693159001), 10 µg/ml DNase I (Roche #10104159001), and flash-frozen for storage at −80°C until purification the following day. After thawing, resuspended cells were supplemented with BugBuster® Protein Extraction Reagent (Millipore #70584-3) before sonication. Lysate was centrifuged in a Sorvall SS-34 fixed angle rotor at 17,000 rpm for 30 min at 4°C. Cleared lysate was flowed over pre-equilibrated HisPur™ Cobalt Resin (Thermo Fisher #89964) in a gravity column. The column was washed 2× with 5 CV lysis buffer (50 mM Hepes, 20 mM Imidazole, 750 mM NaCl, 25 mM Sucrose, 200 µM phenylmethylsulfonyl fluoride (PMSF), 10 µg/ml LPC, 5 mM β-mercaptoethanol (βME), cOmplete™, Mini, EDTA-free Protease Inhibitor Cocktail (Millipore #04693159001)). Protein was eluted using lysis buffer with 200 mM imidazole and flowed over pre-equilibrated Strep-Tactin®XT 4Flow® high-capacity resin (IBA # 2-5030-010). The column was washed 3× with 2 CV strep buffer (50 mM Hepes, 750 mM NaCl, 25 mM Sucrose, 1 mM EDTA, 200 µM phenylmethylsulfonyl fluoride (PMSF), 10 µg/ml LPC, 5 mM β-mercaptoethanol (βME), containing cOmplete™, Mini, EDTA-free Protease Inhibitor Cocktail (Millipore #04693159001), pH 7.75). The protein was eluted using strep elution buffer (50 mM Hepes, 750 mM NaCl, 25 mM Sucrose, 50 mM Biotin, 200 µM phenylmethylsulfonyl fluoride (PMSF), containing cOmplete™, Mini, EDTA-free Protease Inhibitor Cocktail (Millipore #04693159001), pH 7.75). The eluate was concentrated using an Amicon® Ultra centrifugal filter (Millipore #UFC905008) and then buffer-exchanged into CSF-XB buffer (10 mM Hepes pH 7.8, 2 mM MgCl2, 0.1 mM CaCl2, 100 mM KCl, 50 mM sucrose, 5 mM EGTA) using Zeba™ spin desalting columns (Thermo Fisher #87766). Two independent protein preparations of each construct were purified and used across the experiments reported here.

### Immunofluorescence of spindles in egg extracts

Spindle reactions were fixed and processed for immunofluorescence as previously described (Hannak and Heald, 2006). Reactions (50 µl) were fixed with a spindle dilution buffer (80 mM Pipes, 1 mM MgCl2, 1 mM EGTA, 30% glycerol, 0.5% Triton X-100) containing 3.7% formaldehyde for 10 min with rotation at room temperature. Fixed reactions were spun down onto coverslips through a cushion buffer (BRB80 + 40% glycerol) at 5,000 rpm for 20 min at 16°C using a Sorvall HS-4. Coverslips were post-fixed for 5 min in 100% cold methanol, rinsed 3× with PBS-0.1% NP40, and blocked with PBS-3% BSA for 30–60 min. Primary antibody against TPX2 (diluted 1:4000) was added overnight in a humidified chamber at 4°C. The TPX2 antibody recognizes the two recombinant proteins (XL and UF) similarly; it also recognizes endogenous X. laevis TPX2, so both endogenous and recombinant proteins are detected in the images shown. The following steps were carried out at room temperature. Coverslips were rinsed 3× with PBS-0.1% NP40. Secondary antibody (Invitrogen, goat anti-rabbit IgG conjugated to Alexa Fluor 488, 1:500) and 5 µg/ml Hoechst 33258 (Sigma) were added and incubated for 30 min. Coverslips were rinsed 3× with PBS-0.1% NP40 before mounting with ProLong™ Glass Antifade Mountant (Thermo Fisher).

### Spindle shape assay

Images were acquired using an epifluorescence Olympus BX51 microscope with an Olympus PlanApo 63× oil objective and Hamamatsu ORCA-II camera. Exposure times for each channel were set for the sample with the highest fluorescence intensity and kept constant for all replicates of that experiment. Images were cropped using a consistent area. For quantification of spindle-associated fluorescence, a line 24 pixels wide was drawn manually along the spindle axis, from pole to pole in bipolar spindles and from the pole toward chromatin in half-spindles. At each position along the line, intensity was averaged across the 24-pixel width, and the resulting profile was interpolated to 100 points so that the full line length corresponded to 0–100% of spindle length, allowing intensity profiles to be averaged across spindles. For each spindle and channel, background was defined as the 5th percentile of that spindle’s own profile and subtracted, and negative values were set to zero. For TPX2 and tubulin intensity profiles, each background-subtracted profile was then normalized to its own maximum so that it ranged from 0 to 1. The TPX2:tubulin intensity ratio was calculated from the background-subtracted TPX2 and tubulin signals. Spindle shape was analyzed in MATLAB. The ends of the spindle and the ends of the DNA were selected manually, defining one line along the length of the spindle and one line along its width. Spindle length (L) was defined as the pole-to-pole distance along the spindle axis, and spindle width (W) as the width of the spindle at its equator, measured perpendicular to the spindle axis. Pole width (P) was defined as the width of the spindle pole perpendicular to the spindle axis. The aspect ratio was calculated as L/W and the pole-to-equator width ratio as [(P_1_+P_2)_/2]/E where E = W. These lines were also used to define an ellipse that approximately fit the spindle shape. The spindle outline was then determined using the MATLAB “activecontour” function, which applies the Chan–Vese algorithm with the elliptical approximation as a starting point. Each image was then rescaled so that the length and width of the spindle were equal. This transformation simplified the analysis, which assessed whether the rescaled spindle was closer to a circle or to a diamond. The radial profile of the rescaled spindle was then extracted, a discrete fast Fourier transform was applied to extract the Fourier coefficients, *a_n_* and *b_n_*, in the Fourier decomposition

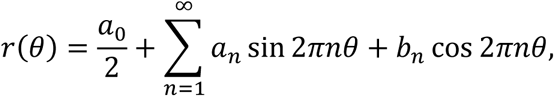

where *r*(*θ*) is the radial profile of the spindle. These coefficients were then compared with those of a circle and a diamond.

Equation for circle:

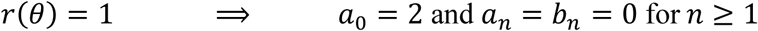

Equation for diamond:

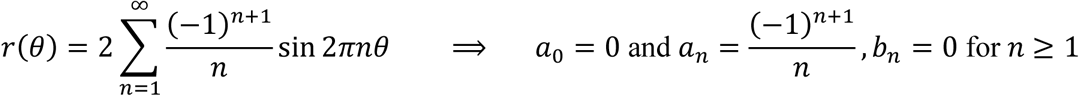

For a circle, all of the signal is contained in the first coefficient, *a*_0_, whereas for a diamond it is contained in the higher-order coefficients. This was used to define a deviation function that measured how close the spindle was to a circle (i.e., an ellipse before rescaling), calculated as

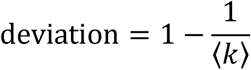

Where 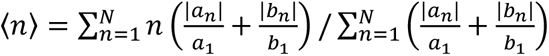 is the amplitude-weighted harmonic mean. This deviation will be exactly 0 for a circle, and approaches 1 for a diamond for sufficiently large *N*.

### Microtubule branching assays

Branching microtubule nucleation was assayed as previously described (Petry et al., 2013). All reactions were performed in the presence of 0.5 mM vanadate (sodium orthovanadate) (New England Biolabs, Inc.). All TPX2 constructs were tested at a final concentration of 0.1 µM. The extract was supplemented with 0.2 µM EB1-mCherry. The reaction mixture was prepared, and TPX2 was added last before 10 µl of the reaction was pipetted into a flow chamber (constructed with double-stick tape, a glass slide, and a 22 × 22 × 0.15 mm coverslip) to start the reaction. Imaging was performed with TIRF microscopy on a Nikon Ti2-E inverted microscope at room temperature (16–18°C). Images were acquired using a Nikon 60× CFI Apo TIRF objective (1.49 NA) and an Orca Fusion Gen III sCMOS camera (Hamamatsu) at 1× magnification using Nikon NIS Elements software. Using a LUNF 4-line laser launch (Nikon Instruments) and iLas2 TIRF/FRAP module (Gataca Systems), total internal reflection fluorescence (TIRF) illuminated a single focal plane of the field and was imaged every 5 s for 10 min. Microtubule plus-end dynamics were analyzed using the comet detection and plus-tip tracking modules of u-track2 (Applegate et al., 2011; Jaqaman et al., 2008). EB1-mCherry comets were detected and tracked using the following parameters: pixel size (0.07 µm), frame interval (5 s), numerical aperture (1.49 NA), and emission wavelengths (509 nm and 610 nm). Growth speed was extracted from the resulting track data. Curvature was determined by selecting three points along the microtubule arc, which uniquely define a circle of radius *r*. Curvature was calculated as *C* = 1/*r*. All statistical analysis and graph generation were carried out in MATLAB.

### TPX2-tubulin focus assay

Foci were assayed as previously described (King and Petry, 2020). For the TPX2-tubulin focus assay, proteins and rhodamine-labeled porcine tubulin were diluted to 2× the final concentration in CSF-XB buffer containing 200 mM KCl, then diluted 1:2 in CSF-XB containing no salt at room temperature to reach a final salt concentration of 0.1 M. The reaction mixture was immediately pipetted into a 10 µl coverslip flow chamber (constructed with double-stick tape, a glass slide, and a 22 × 22 × 0.15 mm coverslip). The slide was placed coverslip-side down into a humidity chamber for 20 min at room temperature to allow foci to settle; the reaction was then imaged. No crowding agents were used. For each condition, at least 100 foci were analyzed in MATLAB. An adaptive thresholding algorithm was applied to each channel to extract clusters of bright pixels, and a cluster-size threshold was imposed to exclude clusters below the minimum focus size threshold. The remaining clusters which were bright in both images, and therefore contained co-localized TPX2 and tubulin, were counted, and the mean brightness of each cluster in each channel was calculated. All statistical analysis and graph generation were carried out in MATLAB.

### Quantification and statistical analysis

Spindle assembly reactions were carried out in three independent egg extract preparations, microtubule growth rate measurements in four, and microtubule curvature measurements in six. In vitro focus assays were performed in three independent experiments. Two independent preparations of each recombinant protein were used across these experiments. The number of spindles, asters, microtubule arrays, or foci analyzed per condition is reported in the corresponding figure legend.

Statistical analyses and graph generation were performed in MATLAB. Normality was assessed for each group using the Lilliefors test. Two-condition comparisons (number of foci, focus size, focus intensity, tubulin-to-TPX2 intensity ratio, microtubule growth rate, and microtubule curvature) were made using unpaired two-tailed t-tests; growth rate was compared using per-aster averages rather than individual EB1 tracks. Three-condition comparisons (spindle length, width, aspect ratio, shape parameter, pole-to-equator ratio, and spindle-associated TPX2 and tubulin fluorescence) were made by one-way ANOVA with Tukey–Kramer post hoc test when all groups were normally distributed, or by Kruskal–Wallis test with Dunn–Šidák post hoc test when they were not. The frequencies of bipolar and half-spindles were compared using Fisher’s exact test with Bonferroni correction. Values are reported as mean ± SD unless otherwise indicated, and differences were considered significant at p < 0.05. Statistical significance, sample sizes, and the tests used are indicated in the corresponding figure legends.

## Acknowledgments

We thank Julia Torvi for her help in establishing the microtubule nucleation assay. We also acknowledge Guadalupe E. Pena for purifying TPX2 proteins. We thank Jordon Ngo for his support and guidance in refining our protein purification procedure. We thank Zachary Wilmott for his assistance in data analysis. We thank members of the Heald Lab for helpful discussions and insights throughout this project.

## Funding

National Institutes of Health MIRA grant R35GM118183 (RH)

Flora Lamson Hewlett Chair in Biochemistry (RH)

Howard Hughes Medical Institute – Gilliam Fellowship GT16704 (MO)

## Author Contributions

Conceptualization: MO, RH

Methodology: MO, LB, GEP, TB, MWP, RH

Investigation: MO

Visualization: MO, TB

Funding acquisition: MO, RH

Project administration: MO, RH

Supervision: RH

Writing – original draft: MO, RH

Writing – review & editing: MO, LB, TB, MWP, RH

---

**Supplemental Figure S1.**
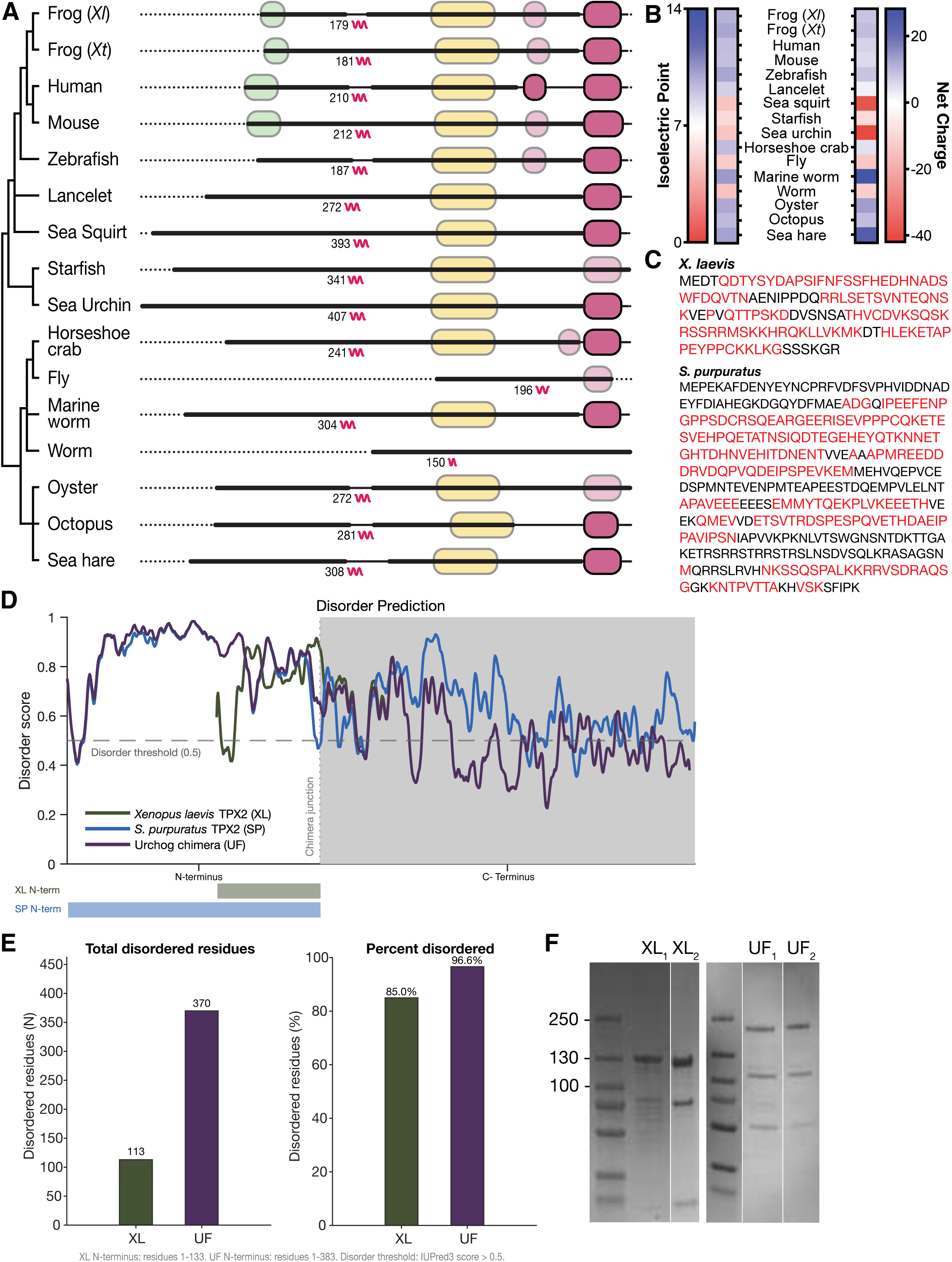
TPX2 domain organization across metazoans and predicted disorder in the N-terminal regions of XL and UF TPX2. **(A)** Domain organization of TPX2 across all 16 metazoan orthologs, with the species tree at left and schematics aligned on the TPX2 domain. Pfam-predicted domains are shown as Aurora-A binding (green), TPX2 importin (yellow), and TPX2 (pink); domains rendered semi-transparent are overlapped by a predicted disordered region. Bold segments of each schematic indicate long disordered regions predicted by Metapredict, and dotted segments indicate absent residues. The red symbol marks the first high-confidence AlphaFold3 (AF3) helix, which is present in all orthologs examined and approximately 32 amino acids long; the adjacent number gives the residue at which the helix begins. Lower panel: mean pairwise identity per alignment position from a multiple sequence alignment of all 16 orthologs, where 1 indicates complete conservation. **(B)** Isoelectric point (pI) and net charge at pH 7.5 of the N-terminal region of all 16 orthologs in (A), defined as residue 1 through the residue preceding the first high-confidence AF3 helix. Values are shown as heatmaps with the scale alongside each column. **(C)** N-terminal amino acid sequences of *Xenopus laevis* and *Strongylocentrotus purpuratus* TPX2. Residues predicted to be disordered are shown in red; predicted ordered residues are shown in black. **(D)** IUPred3 disorder prediction across the full length of *X. laevis* (XL), *S. purpuratus* (SP), and Urchog (UF, a chimera of the *S. purpuratus* TPX2 N-terminus, residues 1–383, fused to the *X. laevis* TPX2 C-terminus, residues 157–715) TPX2. Scores above 0.5 (dashed line) indicate predicted disorder. The chimera junction in UF is marked by a vertical dotted line, and shading indicates the region C-terminal to the junction. The x-axis follows SP and UF numbering; the XL trace is offset so that its C-terminal region aligns with the corresponding region of UF downstream of the junction. Bars below the plot indicate the extent of the XL and SP N-terminal regions. SP (blue) and XL (green) illustrate the sequence origins of the UF (purple) N- and C-terminal regions, respectively; SP protein was not used in functional assays. **(E)** Total number of predicted disordered residues (top) and percentage of N-terminal residues predicted to be disordered (bottom) for XL and UF. Disorder was predicted with IUPred3 using default settings, and residues with a score > 0.5 were classified as disordered. **(F)** Coomassie-stained SDS-PAGE of purified recombinant XL and UF TPX2 from two independent preparations. Molecular weight markers (100, 130, and 250 kDa) are indicated. Both preparations were used for experiments in this study and gave consistent results.

**Supplemental Figure S2.**
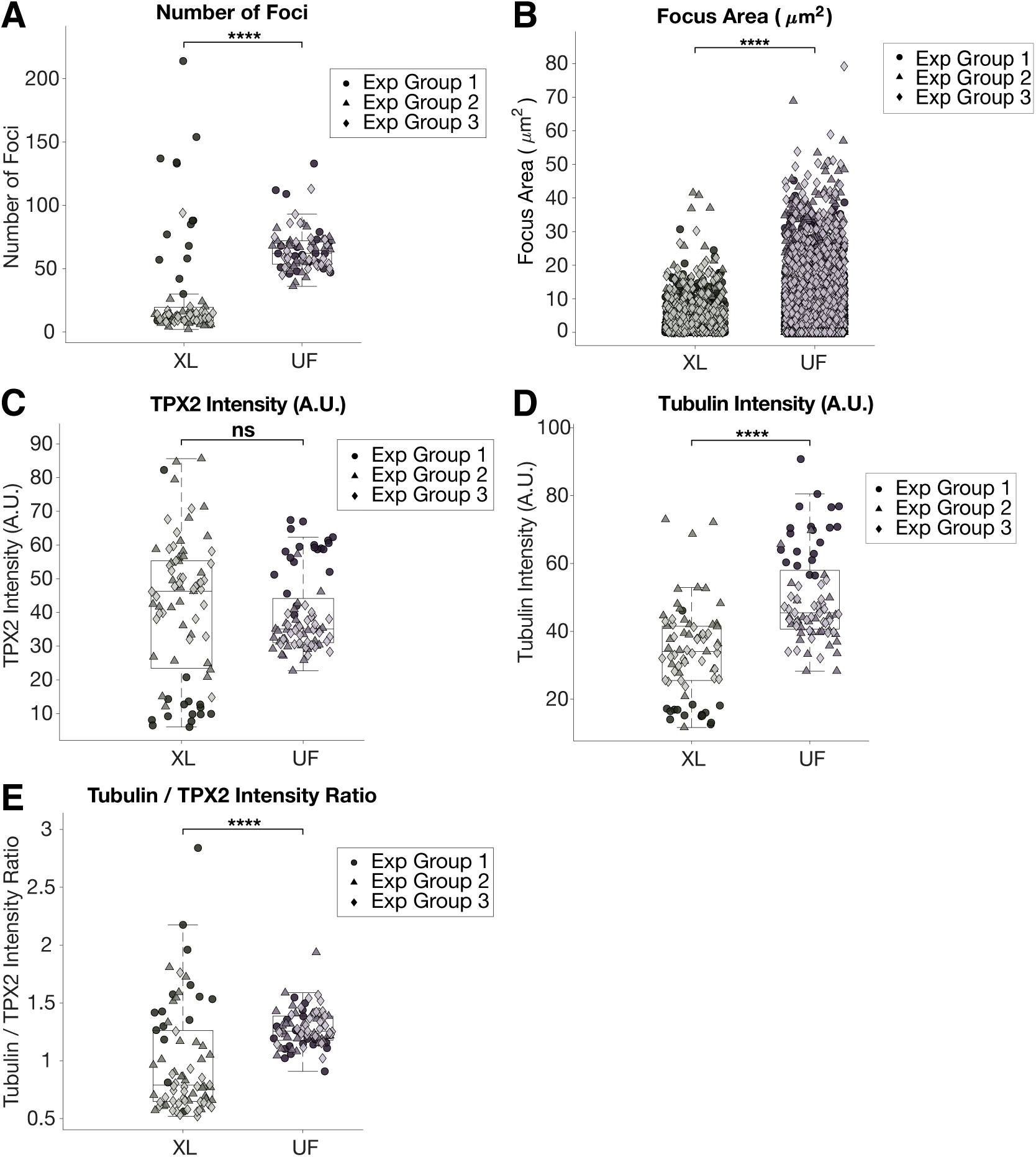
Focus quantification from Figure 2 shown by individual experiment. Data from Figure 2B–F replotted with markers indicating each of the three independent experiments (Exp Group 1–3). *In vitro* foci were formed with GFP-TPX2 (75 nM) and Rho-tubulin (300 nM) for XL and UF TPX2. **(A)** Number of foci per field of view for XL and UF at 75 nM. Each point represents one field of view; n = 75 fields (XL) and 80 fields (UF) from 3 replicates. Unpaired two-tailed t-test, ****p < 0.0001. **(B)** Area of individual foci for XL and UF at 75 nM. Each point represents a single focus; n = 2,151 foci (XL) and 5,192 foci (UF) from 75 and 80 fields, respectively, across 3 replicates. Unpaired two-tailed t-test, ****p < 0.0001. **(C)** TPX2 intensity within foci for XL and UF at 75 nM. Each point represents the mean TPX2 intensity of all foci in one field of view; n = 75 fields (XL) and 80 fields (UF) from 3 replicates. Unpaired two-tailed t-test, not significant. **(D)** Tubulin intensity within foci for XL and UF at 75 nM. Each point represents the mean tubulin intensity of all foci in one field of view; n = 75 fields (XL) and 80 fields (UF) from 3 replicates. Unpaired two-tailed t-test, ****p < 0.0001. **(E)** Ratio of tubulin to TPX2 intensity within foci for XL and UF at 75 nM. Each point represents the ratio for one field of view, calculated from the mean intensities in C and D; n = 75 fields (XL) and 80 fields (UF) from 3 replicates. Unpaired two-tailed t-test, ****p < 0.0001.

**Supplemental Figure S3.**
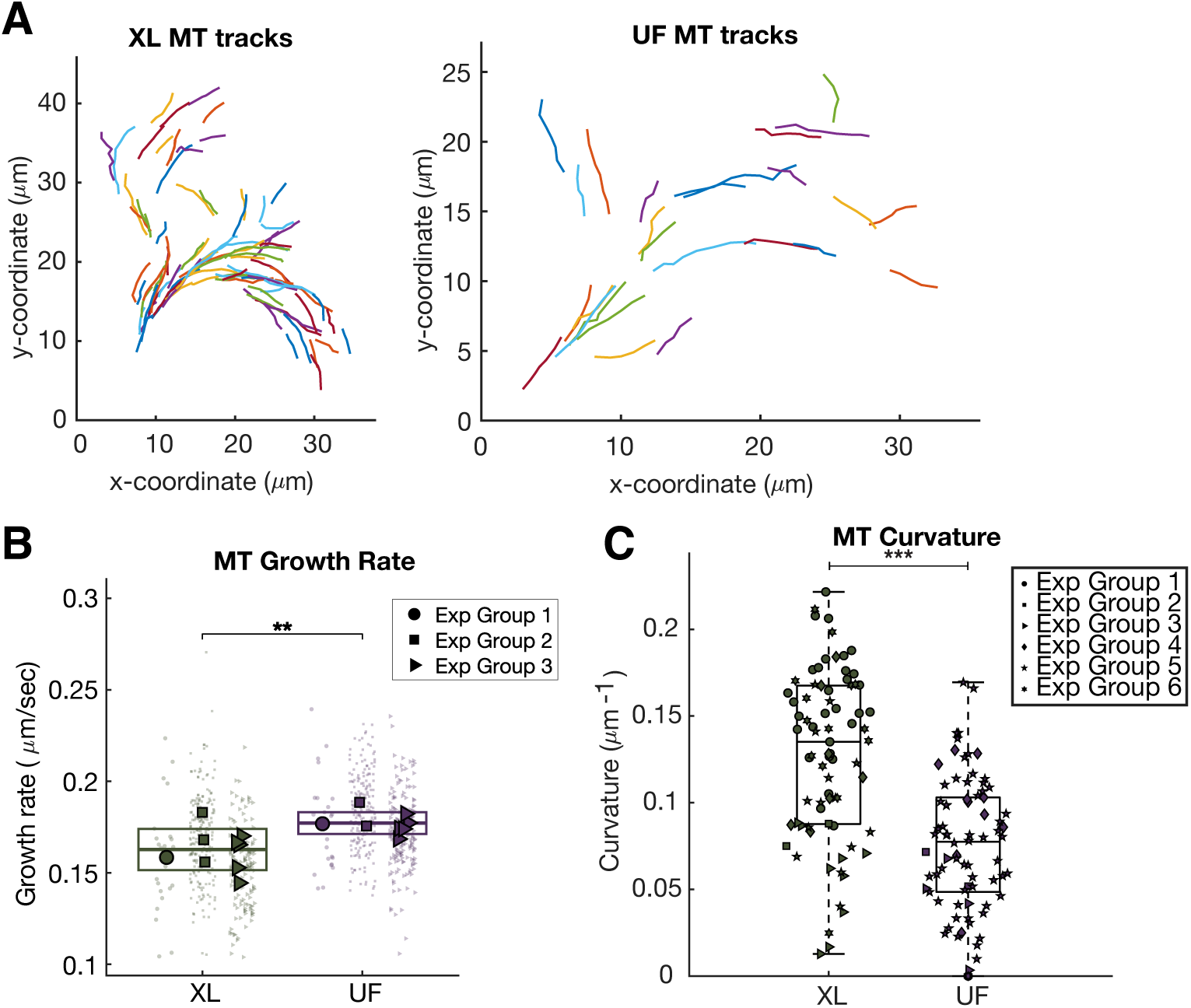
Representative EB1 tracks and replicate-level microtubule growth rate and curvature measurements. **(A)** Representative EB1 comet tracks used to measure microtubule growth rate, generated with u-track2 from single movies of branched microtubule networks grown in *Xenopus laevis* egg extract supplemented with 100 nM XL or UF TPX2 in the presence of endogenous TPX2. EB1, marking growing microtubule plus ends, was imaged every 5 s for 10 min. **(B)** Microtubule growth rate calculated from EB1 comet tracking. Small points are individual EB1 tracks; larger markers are per-aster averages, with marker shape indicating experimental group. Boxes show mean ± SD. The statistical comparison was performed on per-aster averages (n = 9 asters for XL, n = 8 asters for UF, pooled across 4 extracts). Unpaired two-tailed t-test, **p < 0.01. **(C)** Microtubule curvature, calculated as the inverse of the radius of a circle fit to microtubule branching array regions. Each point is one curvature measurement from a microtubule branching array; n = 77 arrays for XL and n = 76 arrays for UF, with marker shape indicating experimental group (n = 6 extracts). Boxes show mean ± SD. Unpaired two-tailed t-test, ***p < 0.001.

**Supplemental Figure S4.**
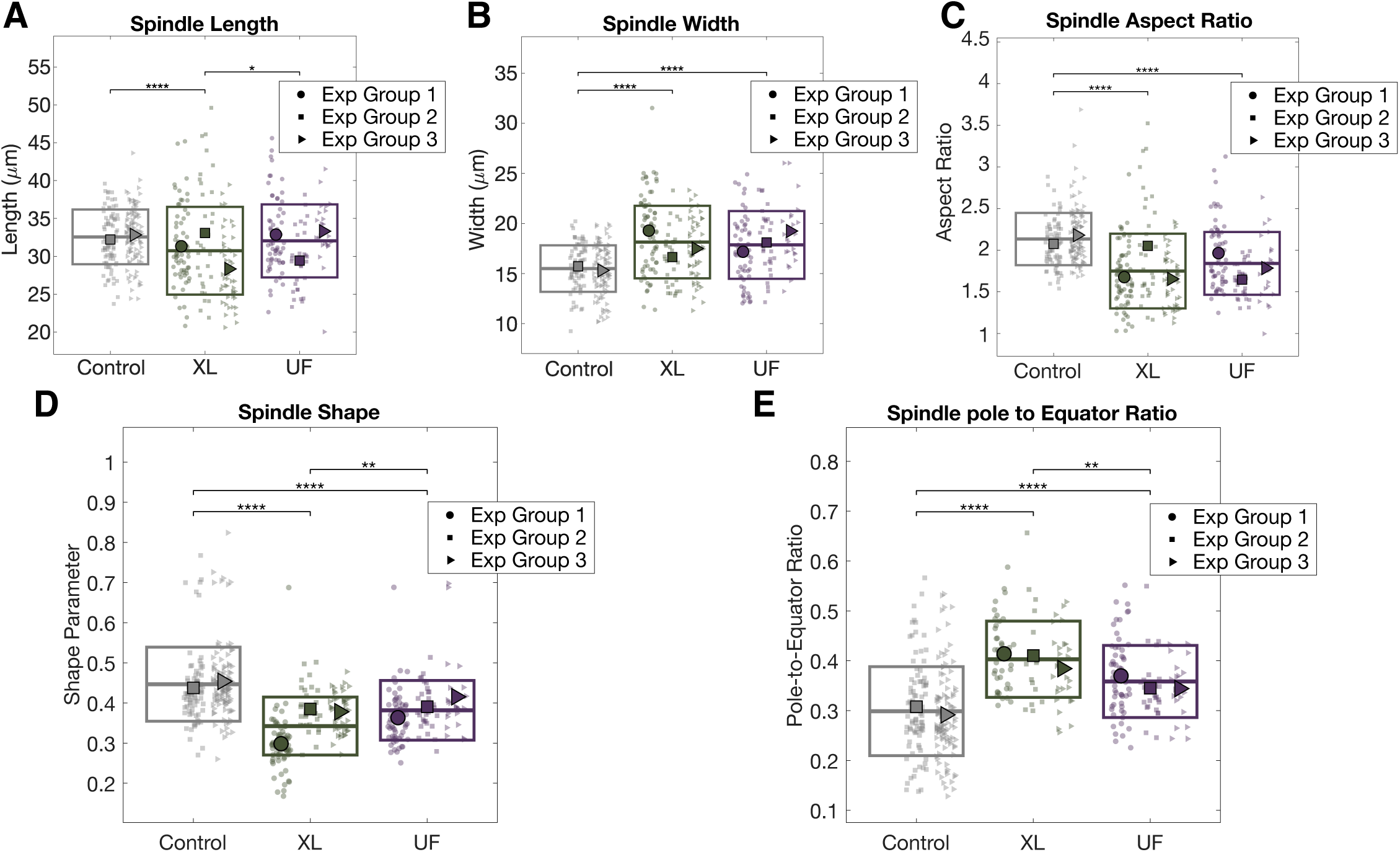
Spindle quantification from Figure 4 shown by individual experiment. Data from Figure 4C–G replotted with markers indicating each of the three independent experiments (Exp Group 1–3). Spindles were assembled in *Xenopus laevis* egg extract after addition of recombinant XL or UF TPX2 at 100 nM. **(A)** Spindle length: pole-to-pole distance, L. Control, 100 nM XL, and 100 nM UF conditions are shown in all panels. n = 182 control, n = 146 XL, n = 115 UF bipolar spindles. Normality was assessed for each group (Lilliefors test). Groups were compared by one-way ANOVA with Tukey-Kramer post hoc test when all groups were normally distributed, or by Kruskal-Wallis test with Dunn-Sidak post hoc test when they were not. *p < 0.05, **p < 0.01, ***p < 0.001, ****p < 0.0001; non-significant comparisons not shown. **(B)** Spindle width: width at the equator, W. **(C)** Spindle aspect ratio: L/W, where L is the spindle length and W is the spindle width. **(D)** Spindle shape parameter, quantifying deviation of the spindle outline from a fitted ellipse defined by spindle length and equatorial width. Values near 0 indicate a close fit to the ellipse; values approaching 1 indicate greater deviation toward a more diamond-shaped spindle. **(E)** Spindle pole-to-equator ratio: r = ((P_1_ + P_2_)/2)/E, where P1 and P2 are the spindle widths measured at each pole, and E is the spindle width at the equator.

**Supplemental Figure S5.**
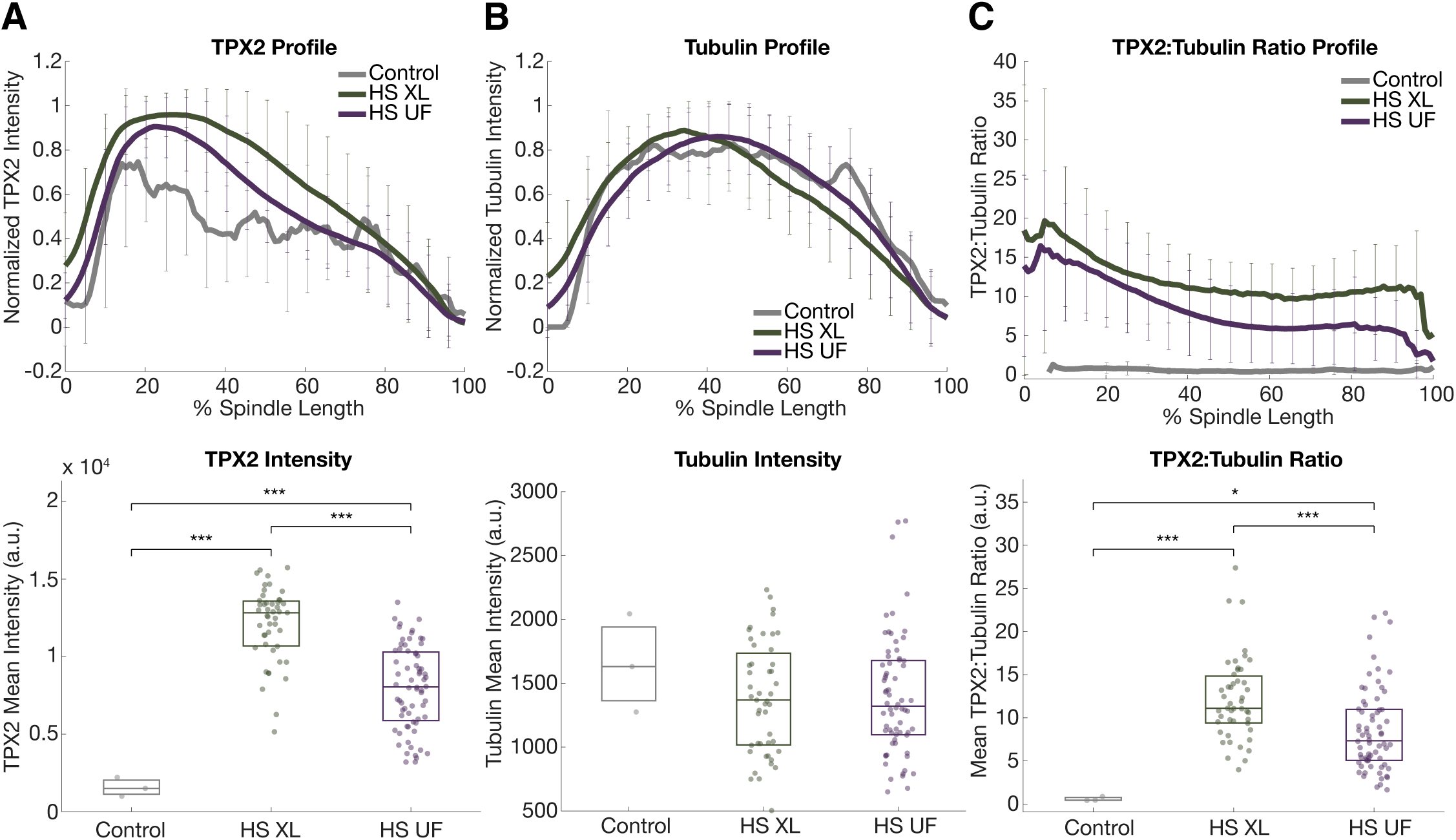
TPX2 and tubulin intensity distribution along the half-spindle axis in extracts with XL or UF TPX2 addition. **(A)** Top: normalized TPX2 intensity along the half-spindle axis (0–100% pole-to-equator) for control, 100 nM XL, and 100 nM UF half spindles. Bottom: mean TPX2 intensity per half spindle for each condition. Profile plots show mean ± SD. n = 3 control, n = 47 XL, n = 68 UF half spindles. Statistical comparisons were performed by one-way ANOVA with Tukey-Kramer post hoc test. *p < 0.05, **p < 0.01, ***p < 0.001; non-significant comparisons not shown. **(B)** Top: normalized tubulin intensity along the half-spindle axis for the same conditions. Bottom: mean tubulin intensity per half spindle for each condition. **(C)** Top: TPX2:tubulin intensity ratio (background-subtracted, TPX2 signal normalized to tubulin signal) along the half-spindle axis. Bottom: mean TPX2:tubulin ratio per half spindle for each condition.

